# RFviewJS: an all-in-one library for RNA secondary structure interactive drawing with chemical probing and covariation annotations

**DOI:** 10.64898/2026.12.15.773945

**Authors:** Elena Rivas, Danny Incarnato

## Abstract

RNA secondary structure visualization is essential for analyzing and communicating structural RNA biology. Existing tools are often limited in their capabilities, such as support for covariation data and large alignment files, and generally do not provide easy and customizable web visualization. Here we introduce RFviewJS, a self-contained, zero-dependency JavaScript library capable of rendering interactive RNA secondary structures with support for multiple file formats (dot-bracket, CT and Stockholm), chemical probing reactivity data, consensus structure from multiple sequence alignments, base-pair and helix-level covariation annotation, pseudoknot rendering, RNA 3D motif annotation, animated transitions between alternative secondary structures for the same RNA, and direct fetching of Rfam family alignments. The best drawing layout that minimizes helix overlaps is automatically selected between the Radiate, Extended Radiate, and NAView algorithms, besides the possibility of further adjusting structures by manual helix rotation. The library is provided both as a single JavaScript file that can be easily embedded in web pages, with layout control via CSS, and as a standalone Electron application for all major operating systems (Windows, Linux and macOS). RFviewJS is freely available under the MIT license at https://rfview.incarnatolab.com and https://github.com/dincarnato/rfviewjs.

**GRAPHICAL ABSTRACT:** 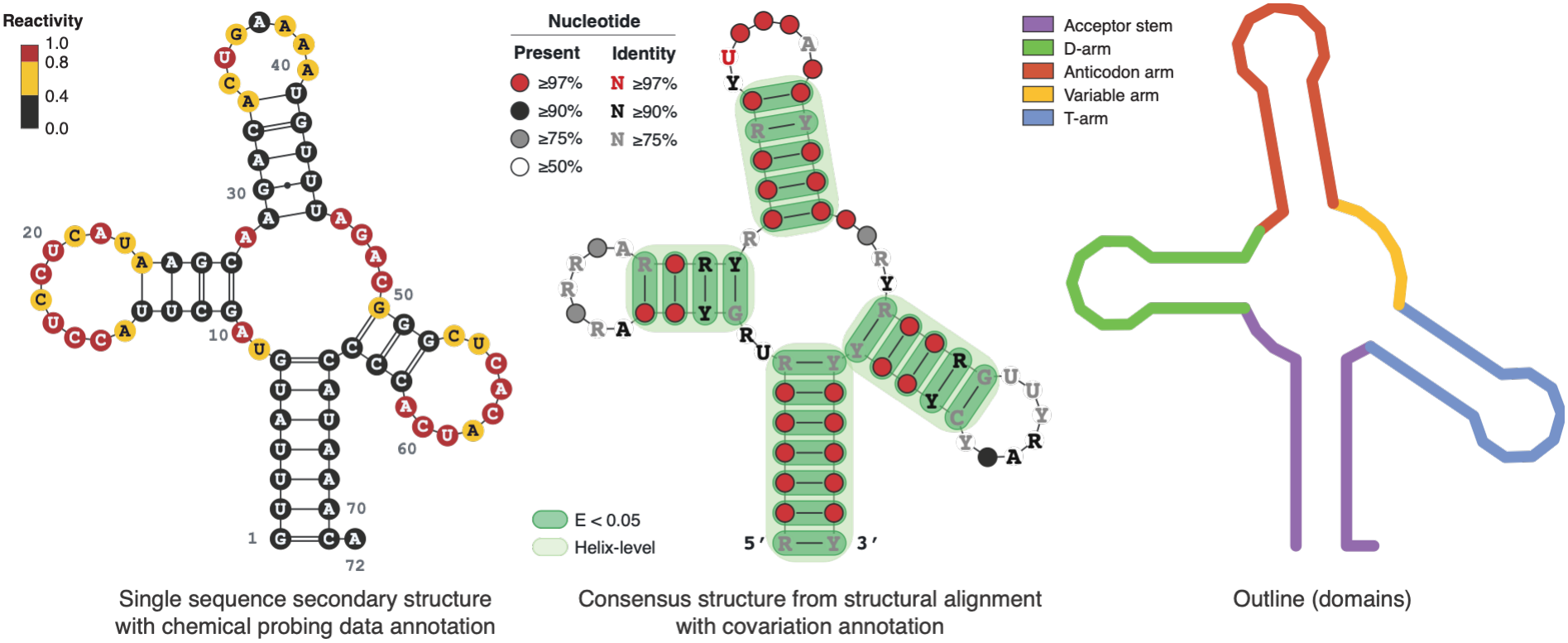

## INTRODUCTION

Visualizing RNA secondary structure, the network of base pairs that forms short, interconnected helices, is essential both for understanding RNA function and for comparing structural variants. These visualizations are often enriched with additional data: chemical probing reactivities for structures of individual sequences, or covariation evidence for consensus structures inferred from alignments of homologous structural RNAs.

Several tools address these needs. VARNA (1) draws structures with the Radiate and NAView layouts in a Java application, with interactive editing and base-level annotation, but modern browsers do not allow embedding Java applets in web pages. Forna (2) renders structures in the web browser using a force-directed layout, which limits the ability to manually rearrange helices in a structure, and it relies on server-side components. RNAcanvas (3) offers detailed interactive editing of 2D diagrams, but it struggles with larger RNAs and it does not provide support for consensus structure drawing from structural alignments and covariation annotation. R2R (4) provides this functionality, but it does not run in a browser, and it can only generate static structures, with complex layouts requiring manual adjustment through non-trivial layout commands added to the alignment file. R2DT (5, 6) maps new sequences onto curated templates, which gives consistent layouts but only for the few RNA families with a matching template. At present, no tool combines automatic layout selection with minimized overlaps for large RNAs, consensus structure drawing from structural alignments, and support for chemical probing and covariation annotations in a library easily embedded in third-party web pages.

To fill this gap, here we introduce RFviewJS, a self-contained, zero-dependency JavaScript library (and the associated desktop version) to visualize RNA secondary structures with minimal overlap between helices and with support for a wide range of structural annotations such as chemical probing, pairwise covariation information, pseudoknots and other higher order non-canonical interactions, amongst others. RFviewJS provides an interface for the user to interact and customize the visualizations, which can be easily exported as vector graphics.

## MATERIAL AND METHODS

### Library architecture

RFviewJS is implemented as a single self-contained ES5-compatible JavaScript file, with zero runtime dependencies, which exports a single global class `RFviewJS`. Use of RFviewJS in a webpage simply requires:

~~~
<script src=“RFview.js”></script>
~~~

The library may also be loaded directly from the official CDN:

~~~
<script src=“https://rfview.incarnatolab.com/scripts/RFview.js“></script>
~~~

The viewer is instantiated by constructing an RFviewJS object and passing a DOM container element, sizeable via standard CSS.

### Layout algorithms

RFviewJS currently implements two popular algorithms for RNA secondary structure rendering: NAView and Radiate. The NAView algorithm (7) was ported from the ViennaRNA Package (8), and modified to enable manual helix rotation, while the Radiate algorithm (9) was ported from VARNA (1), and modified to enable helices to be drawn mirrored below the line of the outer loop. We further implemented a third algorithm, called Extended Radiate, that expands the original Radiate algorithm so that, whenever two neighboring domains standing on the exterior loop collide, it pushes them apart along the horizontal line by stretching the backbone between them. The layout algorithm can be selected: (a) via the toggle in the interactive interface; or (b) via the `--layout` parameter of the CLI. When the layout mode is set to `auto` (default), all algorithms are applied, and the one yielding the diagram with fewer helix crossings is automatically selected (order: Extended Radiate > Radiate > NAView). Users are allowed to interactively switch between the three algorithms, as well as to manually rearrange helices or individual bases, while retaining any loaded annotation.

### File format support

RFviewJS supports three primary structure input formats: (1) Dot-bracket notation (with pairs defined as `(/), [/], {/}, </>`, or upper/lower-case letter pairs); (2) CT (connectivity table) format; and (3) Stockholm alignment files (must contain the `#=GC SS_cons` structure annotation line). Files can be loaded: (a) via the interactive interface, using the “Load structure/reactivity/annotation” dialog, or by direct drag-and-drop onto the viewer canvas; (b) via the `--structureFile` parameter of the CLI; or (c) programmatically via the `load()` method. Multiple Stockholm files can be first pre-parsed into a structure array via the `parseStockholmFile()` method and then passed as to the `load()` method. Furthermore, Stockholm alignments can be directly retrieved for RNA families from the Rfam database (10) via: (a) the interactive interface, using the “Fetch alignment from Rfam” dialog; or (b) the `--rfam` parameter of the CLI. Alternatively, RFviewJS allows direct input of a sequence and its cognate structure (in dot-bracket notation) via the “Manually enter sequence & structure” dialog.

### Annotation of reactivity data

Reactivity data from chemical probing experiments can be provided: (a) via the interactive interface, using the “Load structure/reactivity/annotation” dialog, or by direct drag-and-drop onto the viewer canvas, as RNA Framework-compliant XML files (11); (b) via the `--xml` parameter of the CLI; or (c) programmatically via the `load()` method. Values are mapped to base fill colors using a configurable color map. Three color map modes are supported: (a) a default three-tier discrete color scheme (black/yellow/red for low/medium/high reactivities); (b) a user-defined gradient between two colors; or (c) a custom color map with an arbitrary number of stops, rendered either as discrete or gradient.

### Visualization of consensus structures from Stockholm alignments

Stockholm alignments are processed as a stream, which enables parsing of large files (>10,000 sequences), to generate a consensus structure visualization in the style of the R2R software (4). Alignments are pre-processed to: (a) discard columns with gaps in ≥ 75% of the sequences; (b) discard base-pairs broken by gap removal; (c) turn Ts into Us. Each column is then rendered as it follows. Nucleotides present at 97%, 90% or 75% frequency appear as red, black or grey letters. For the remaining positions, a circle shows how often the column holds any base, coloured red, black, grey or white at 97%, 90%, 75% and 50%.

Furthermore, in the depiction of consensus RNA structures on alignments, the frequency of residues per column is calculated after the sequences present in the alignment are weighted in order to avoid over-representation of very similar sequences. We use the Gerstein/Sonnhammer/Chothia tree weighting algorithm (12) for alignments with fewer than 1,000 sequences, or the Henikoff position-weighing algorithm otherwise (13).

Pseudoknots and other non-nested or tertiary interactions (`#=GC SS_cons_` annotations) are marked onto the structure diagram and displayed as separate insets. Mouse hovering on the insets highlights the corresponding interactions on the structure.

For the “Alignment mode” visualization, only the first 1,000 sequences of an alignment are retained.

Base-pairs can be dynamically colored by % canonical base-pairs, or by covariation support (see next paragraph).

### Annotation of base-pair and helix-level covariation in consensus structures

RFviewJS does not infer covariations itself, but rather it enables the visualization of significant covariations identified using specialized software, such as R-scape (14, 15).

Base-pair and helix level covariation data produced by R-scape for a sequence alignment (`.cov` and `.helixcov` files) can be directly loaded on a consensus structure: (a) via the interactive interface, using the “Load structure/reactivity/annotation” dialog, or by direct drag-and-drop onto the viewer canvas; (b) via the `--basePairAnno` or `--helixCovAnno` parameters of the CLI; or (c) programmatically via the `loadCov()` method.

Since version 2.6.12 (July, 2026), R-scape/CaCoFold has adopted RFview to directly produce SVG/PDF outputs of its consensus structures including covariation annotations both at the nucleotide and helix levels.

### RNA outlines and coloring of RNA domains

RFviewJS implements an “Outline mode”, which only renders the backbone of the RNA. This simplified representation is particularly useful to display different structural domains of large RNAs. Users can manually select portions of the structure and color them to mark different structural domains of the RNA. A named color legend is automatically generated, and users can manually define colors and domain names.

### Animated transitions for alternative structures

When multiple alternative structures for the same sequence are loaded simultaneously, switching between them triggers a smooth animated transition. Base circles and backbone segments interpolate smoothly from their position in the source structure to the corresponding position in the target structure. The transition duration can be modified, and the animation can be disabled entirely.

### Structure export

The interface enables export of structure diagrams in SVG format. Additionally, the CLI provides direct export in PDF format.

### Theming

RFviewJS ships with 14 color themes (catpuccin, contrast, dark, dracula, forest, grey, light, midnight, nord, ocean, rosepine, solarized-dark, solarized-light, and warm). The entire interface, as well as all structural colors (backbone, base circles, base-pair bonds, pseudoknot arcs, annotation boxes, and legend text) are defined as CSS variables, allowing full theme customization.

### API and documentation

A full description of the API, and a complete documentation of RFviewJS is available on Read the Docs at https://rfviewjs-docs.readthedocs.io/.

### Standalone executables

RFview (standalone version of the RFviewJS library) is provided as an Electron application, packaged as an AppImage or RPM/DEB package for Linux (x86_64 and arm64 versions), or as a native executable for macOS and Windows. Furthermore, the RFview-cli headless version is provided as AppImage for Linux for fast programmatic and batch use. The same functionality is provided by the native binary on macOS.

## RESULTS

We present here RFviewJS sample outputs for RNA secondary structures with chemical probing data overlay, and consensus RNA secondary structures with covariation support from Rfam alignments. These structures were automatically generated, without any manual helix adjustment. For comparison, we display them side-by-side to structures generated using the standard Radiate layout adopted by tools such as VARNA (1) (for standard structures) and R2R (4) (for structural alignments), two of the most widely used state-of-the-art tools for RNA secondary structure drawing.

We showcase RFviewJS’ ability to automatically select the best layout yielding the fewest overlaps on the *in vitro* SARS-CoV-2 genome structure, folded using SHAPE reactivity data from Manfredonia *et al*., 2020 (16) (Fig. 1). As displayed for a sample region (nt 1100-1960), the standard Radiate layout (Fig. 1, top) yields a significant number of helix overlaps, while the Extended Radiate layout implemented in RFviewJS efficiently avoids them by stretching the single-stranded loop between consecutive structure elements (Fig. 1, bottom). For reference, drawing the entire *in vitro* structure of the SARS-CoV-2 genome using the Radiate layout yields 1,007 helix crossings, while using the Extended Radiate layout reduces these to 201 (5-fold less) by introducing 89 stretches in the outer loop segment (Supplementary Fig. 1).

**Figure 1.**
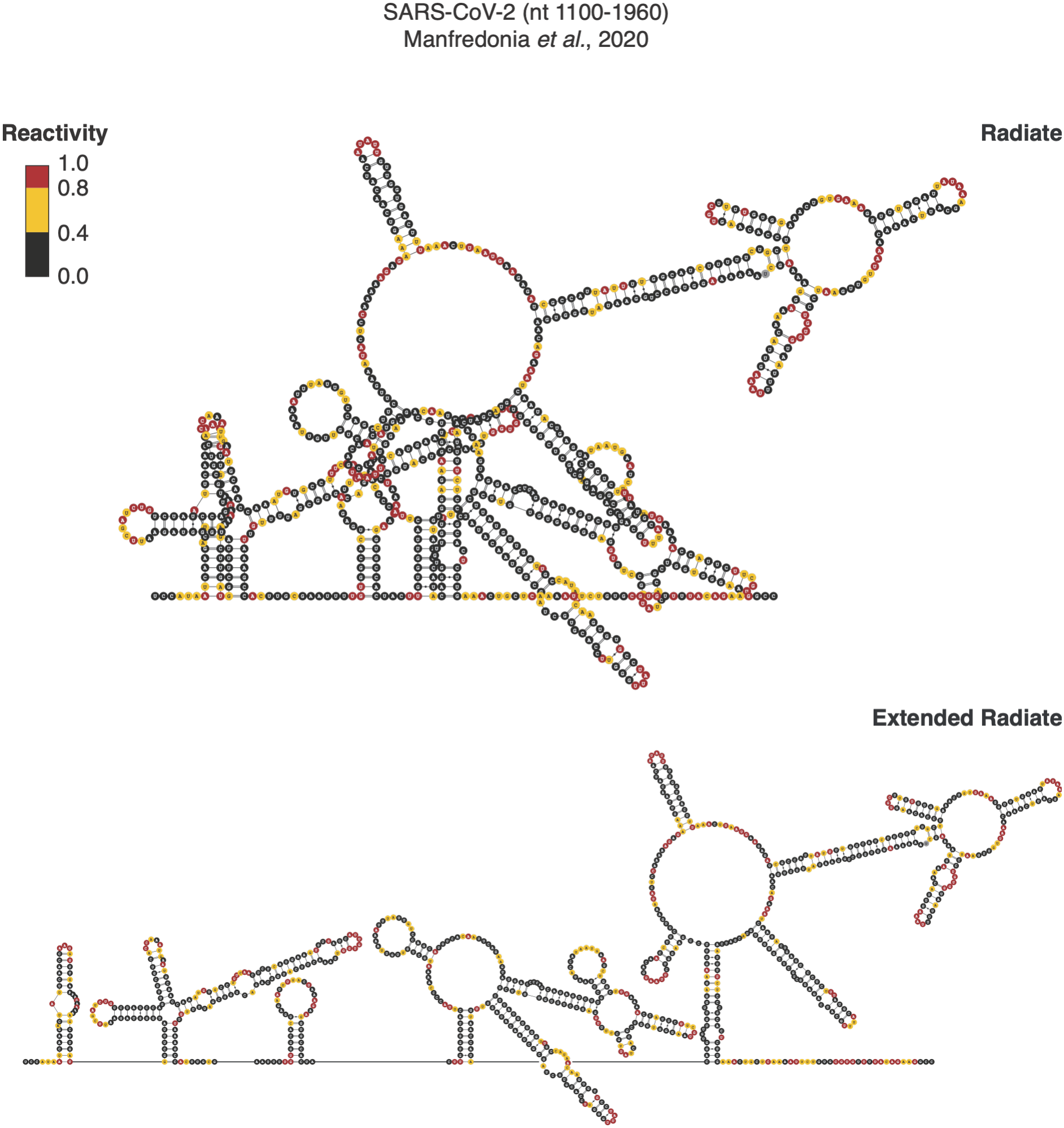
Comparison between Radiate and Extended Radiate algorithms. Comparison of a portion of the *in vitro* SARS-CoV-2 genome (nt 1100-1960), rendered using the standard Radiate algorithm adopted by tools such as VARNA (top), and RFviewJS’ Extended Radiate algorithm (bottom). Structure and reactivities were obtained from Manfredonia *et al*., 2020.

Similarly, RFviewJS generates significantly improved, non-overlapping structures starting from structural alignments as compared to R2R, both for small structures such as the Flavivirus 5′ UTR (Rfam family ID: RF03546) and the vertebrate telomerase RNA (Rfam family ID: RF00024) (Fig. 2), for which the Extended Radiate layout is automatically picked, and for larger structures such as the bacterial SSU rRNA (Rfam family ID: RF00177) (Supplementary Fig. 2), for which the NAView layout is preferred.

**Figure 2.**
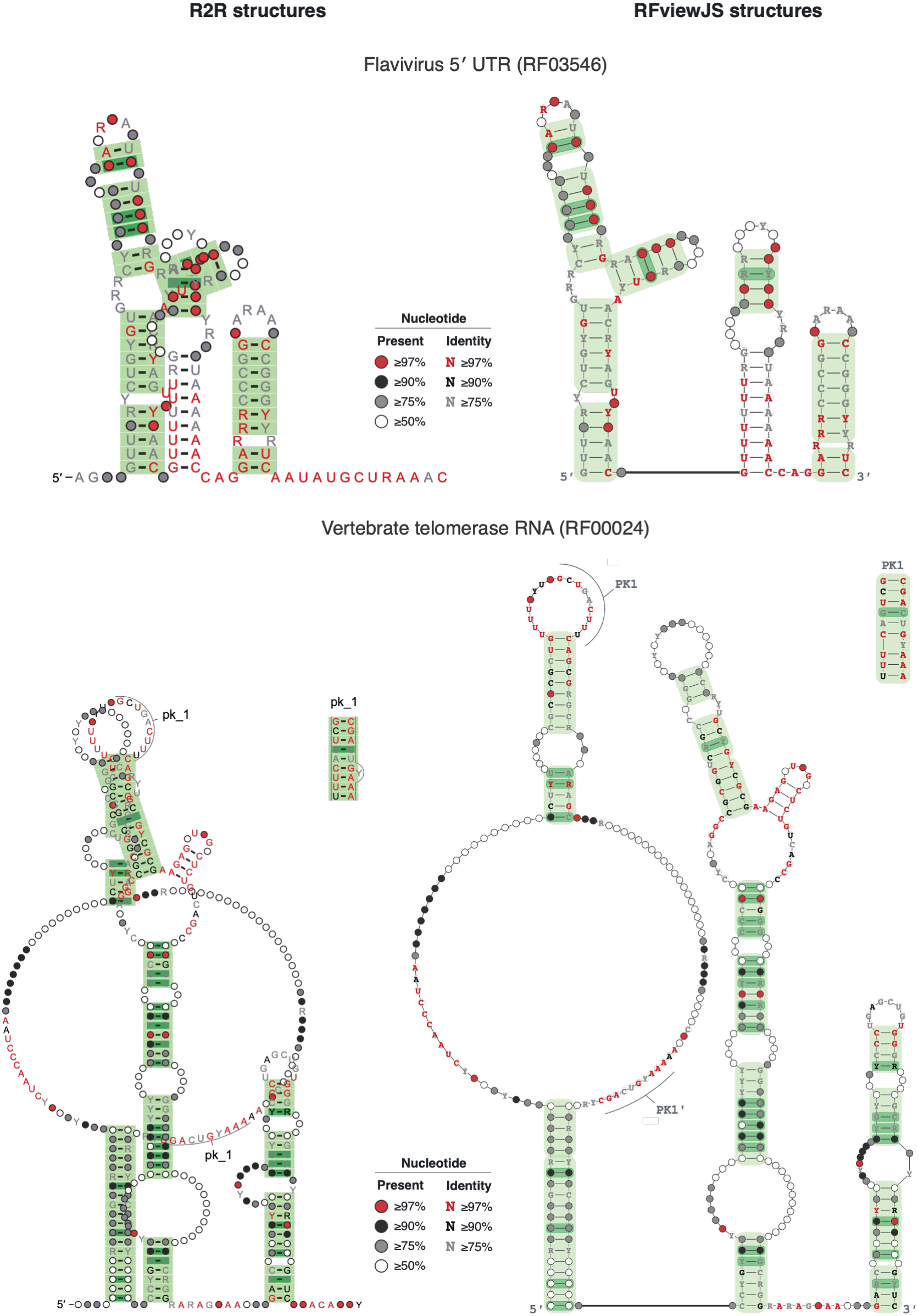
Comparison between consensus structures from Rfam structural alignments generated using R2R and RFviewJS. Examples of consensus structures generated from Rfam structural alignments for families RF03546 (top) and RF00024 (bottom), using either R2R (left) or RFviewJS (right). RFviewJS adopts the Extended Radiate layout for these structures, yielding no helix overlaps. Base pairs showing significant covariation (as determined by R-scape) are boxed in dark green (E < 0.05). Helices showing helix-level covariation support (E < 0.05) are boxed in light green.

Next to the rendered consensus structure for a given alignment, RFviewJS further enables direct visualization of the sequence alignment (up to 1000 sequences), with color-coded helices (Fig. 3).

**Figure 3.**
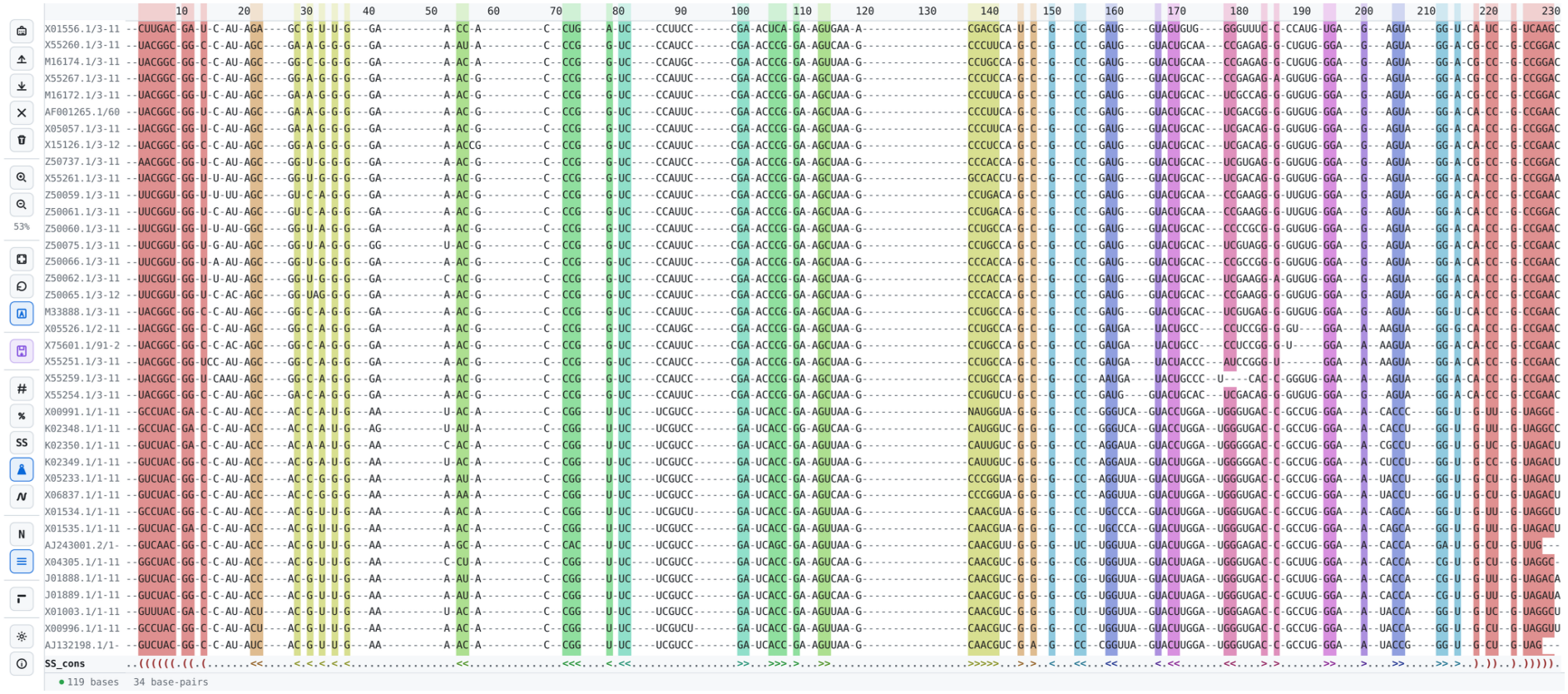
Alignment view. Example of a structural alignment visualized in Alignment Mode. Base-paired residues are highlighted using different colors, depending on the parent helix.

Finally, RFviewJS provides an “Outline mode” function, which enables rendering only the backbone of a given RNA structure, further allowing the user to highlight different portions of the structure with different colors. This type of representation is particularly useful to easily visualize alternative base-pairing arrangements across alternative structures in a conformational ensemble (17–19) (Fig. 4), or to highlight different structural domains of large multi-domain RNAs (20) (Supplementary Fig. 3).

**Figure 4.**
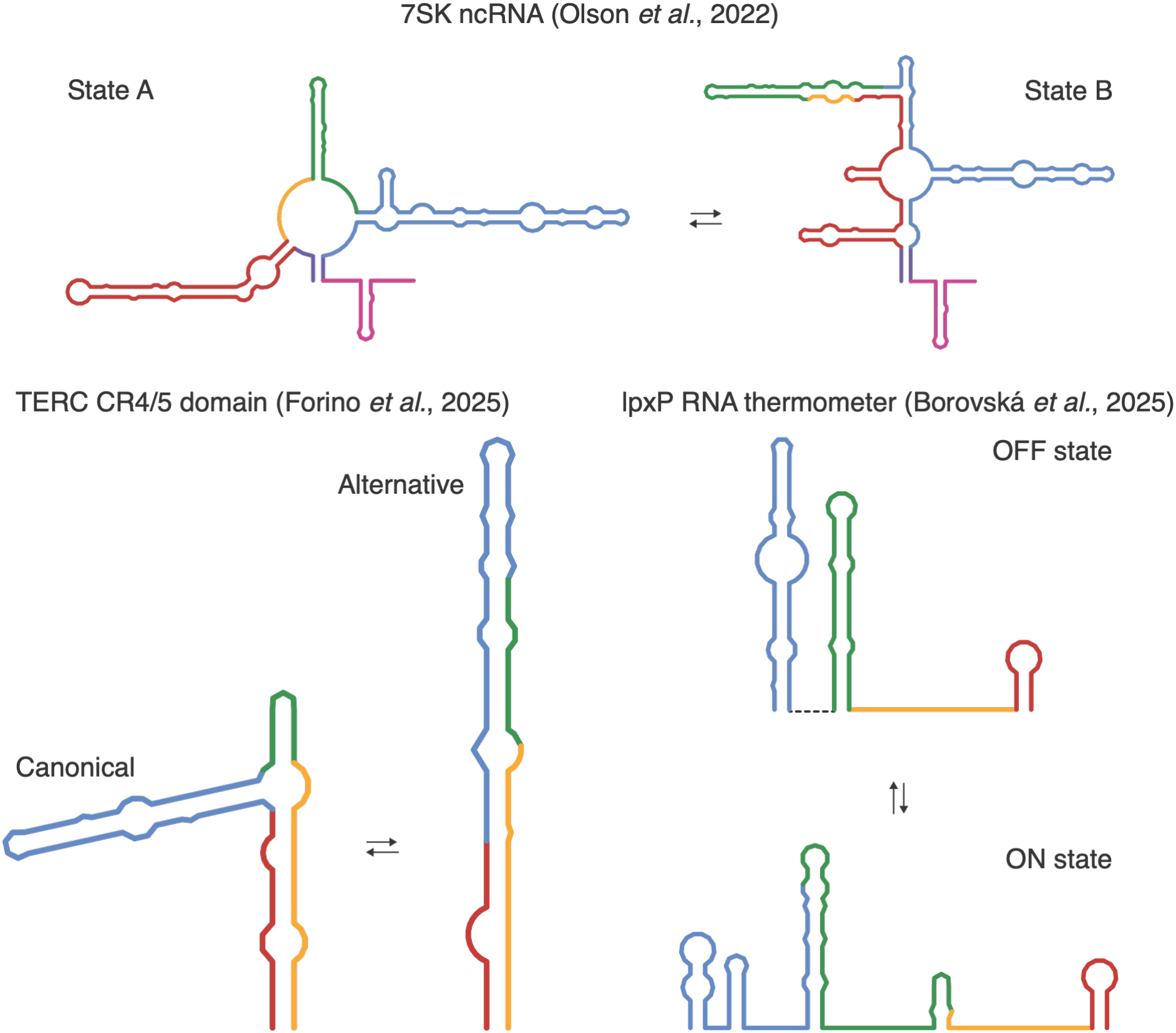
Examples of structural rearrangements across various RNA secondary structural ensembles, visualized in Outline mode. Sample outline representations of two-state secondary structure ensembles for the human 7SK ncRNA and telomerase RNA component (TERC) CR4/5 domain, and the *E. coli* lpxP RNA thermometer. Helix orientation was manually adjusted here to enable easier visual comparison of the two conformations.

## DISCUSSION

RFviewJS places interactive RNA secondary structure drawings on any web page with one script tag. Earlier tools forced users to choose between interaction, data integration and ease of deployment. VARNA supports interactive drawing but runs on Java, which current web browsers no longer support. R2R produces polished consensus diagrams from Stockholm alignments, but only as static files. Browser-based tools have closed part of this gap: forna depends on external JavaScript libraries, R2DT runs server-side and RNAcanvas runs as a standalone web application. To our knowledge, RFviewJS is the only library to combine chemical probing reactivities, alignment consensus and covariation support in a single embeddable view. The library is one JavaScript file with no dependencies, all parsing and layout run in the client, and a single constructor call embeds a complete viewer in an existing page. CSS variables control every color of the interface and of the drawing, enabling restyling of the viewer without any code editing. The same library drives the standalone application and the headless command-line tool, so figures from batch pipelines match the interactive web view. Three resources already build on this design: the Rfam web server, R-scape and the LaRNAl Platform (https://larnal.imol.institute/) all embed RFviewJS for structure display.

Automatic layout quality is the second advantage. Radiate layouts from VARNA and R2R often produce overlapping helices on long RNAs, and users then repair them by hand. Tools such as RNAcanvas mitigate this for medium-sized RNAs but cannot easily scale to large structures. For instance, all our attempts to render the full-length SARS-CoV-2 genome using RNAcanvas failed. The Extended Radiate algorithm resolves collisions between neighboring domains of the exterior loop by stretching the single-stranded linker between them, and auto mode keeps whichever of Extended Radiate, Radiate and NAView yields the fewest crossings. On the *in vitro* SARS-CoV-2 genome, Extended Radiate reduced backbone crossings fivefold relative to Radiate, from 1,007 to 201, with no manual intervention (Fig. 1 and Supplementary Fig. 1). Stretching acts only on the exterior loop, so crossings inside large domains persist, and manual helix rotation addresses these cases.

A large structure such as that of the SARS-CoV-2 genome (29,903 nt) is rendered in ∼10 seconds in Extended Radiate layout (< 2 seconds for standard Radiate and NAView) on a standard laptop and smoothly edited by the user without any major lag time, making RFviewJS suitable for both small and large RNAs.

## ACKNOWLEDGEMENTS

We would like to acknowledge the staff of RNAcentral and Rfam, as well as the users of RFviewJS for bug reporting and feature requests that helped enhance the library.

## AUTHOR CONTRIBUTIONS

D.I. designed and implemented the RFviewJS library. E.R. debugged and improved the drawing of consensus structures from Stockholm alignments. Bug discovery, code cleanup and optimization was performed with the help of Anthropic’s Claude AI (Opus 5.5 model), manually verified and implemented in agreement with th AI-suggested pseudocodes.

## DATA AVAILABILITY

The RFviewJS library is available from https://github.com/dincarnato/rfviewjs. Executables are available from https://github.com/dincarnato/RFviewJS/releases. The web version is available from https://rfview.incarnatolab.com.

