## Supplementary Information for "RFviewJS: an all-in-one library for RNA secondary structure interactive drawing with chemical probing and covariation annotations"

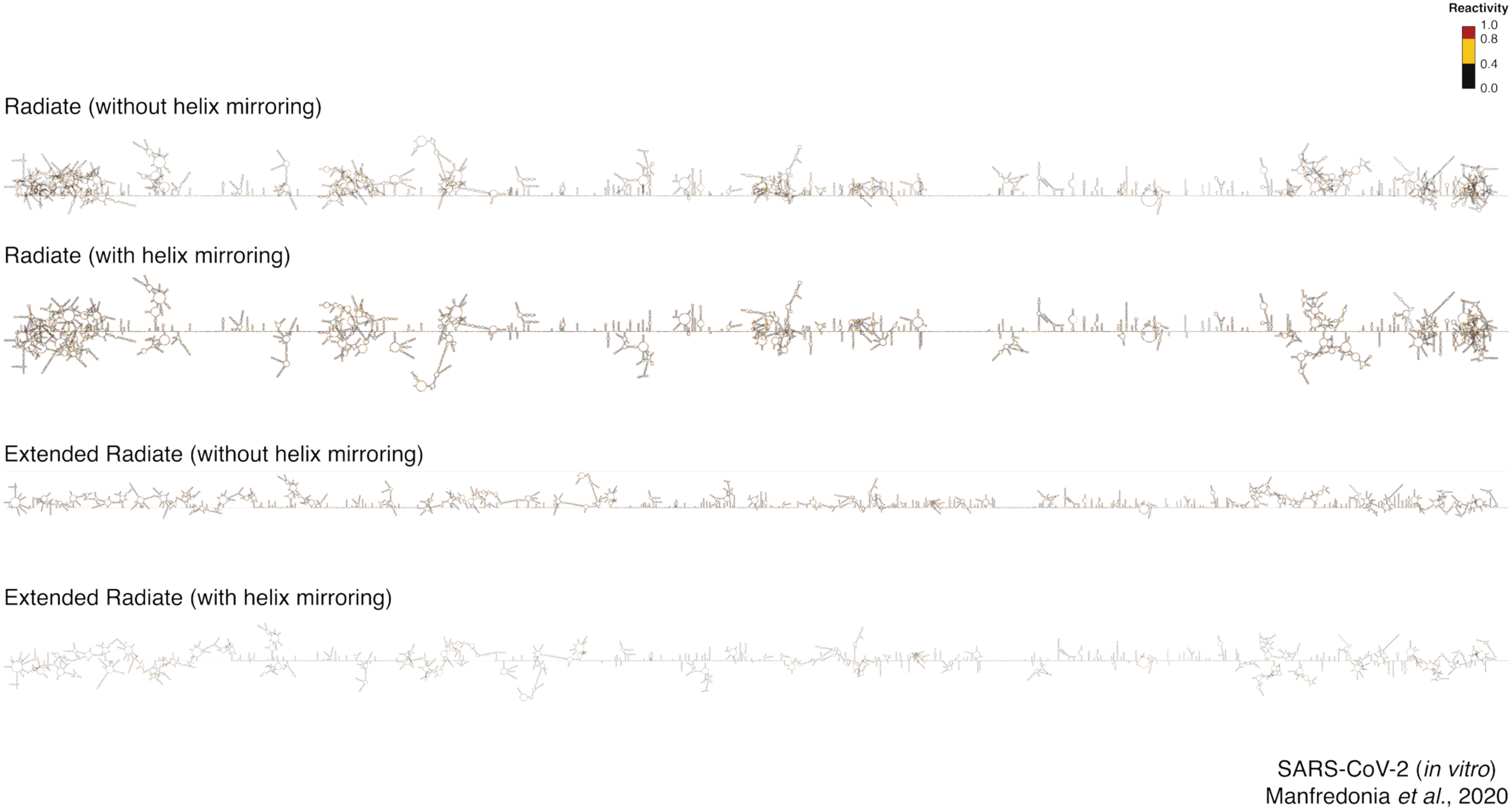


**Supplementary Figure 1.** Full-length SARS-CoV-2 genome (29,903 nt) from Manfredonia *et al.*, 2020 rendered using different layouts, with overlaid reactivities from *in vitro* SHAPE probing.

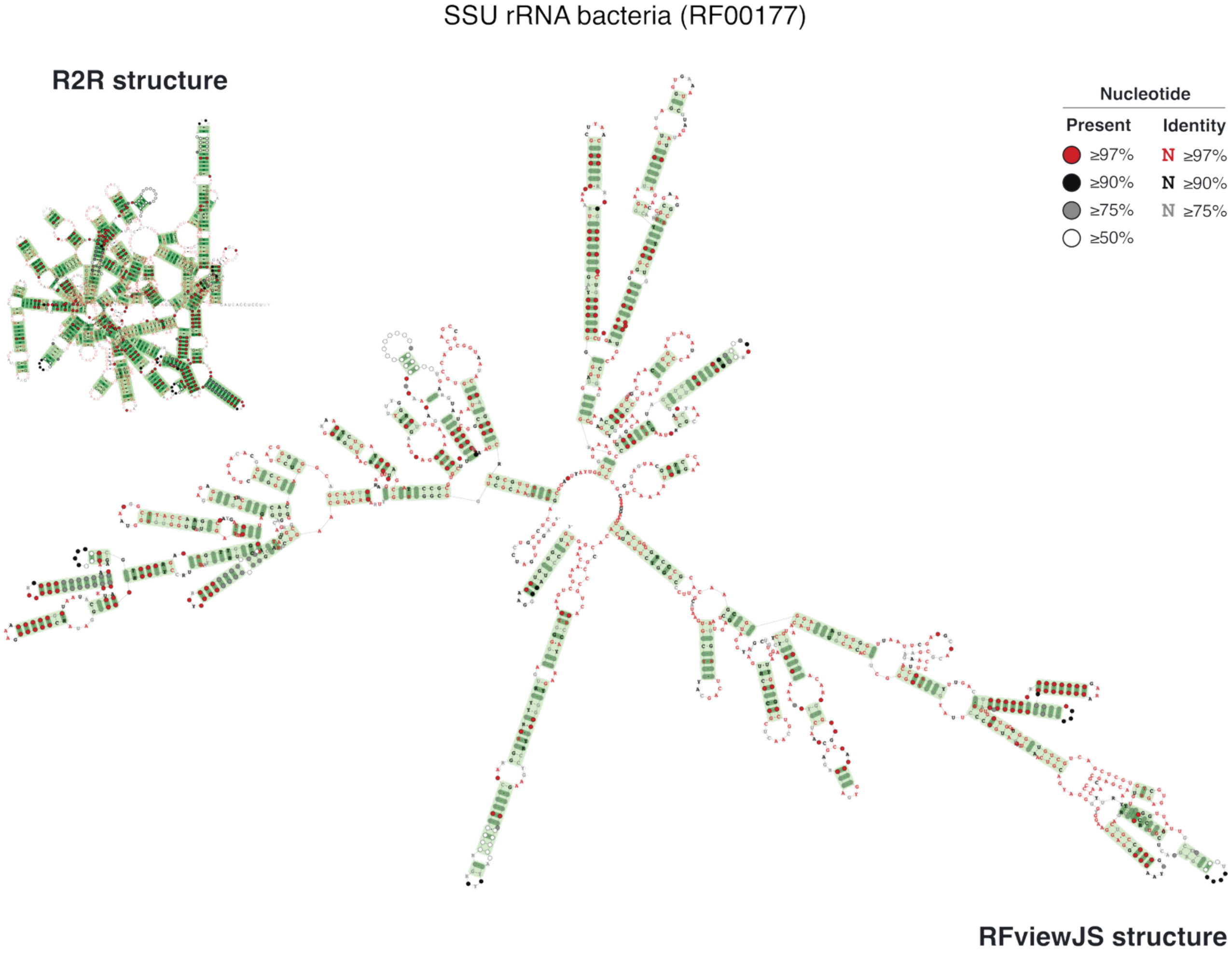


**Supplementary Figure 2.** Examples of consensus structure generated from Rfam structural alignment for family RF00177, using either R2R (top-left) or RFviewJS. RFviewJS adopts the NAView layout for this structure, yielding no helix overlaps. Base pairs showing significant covariation (as determined by R-scape) are boxed in dark green ($E < 0.05$). Helices showing helix-level covariation support ($E < 0.05$) are boxed in light green.

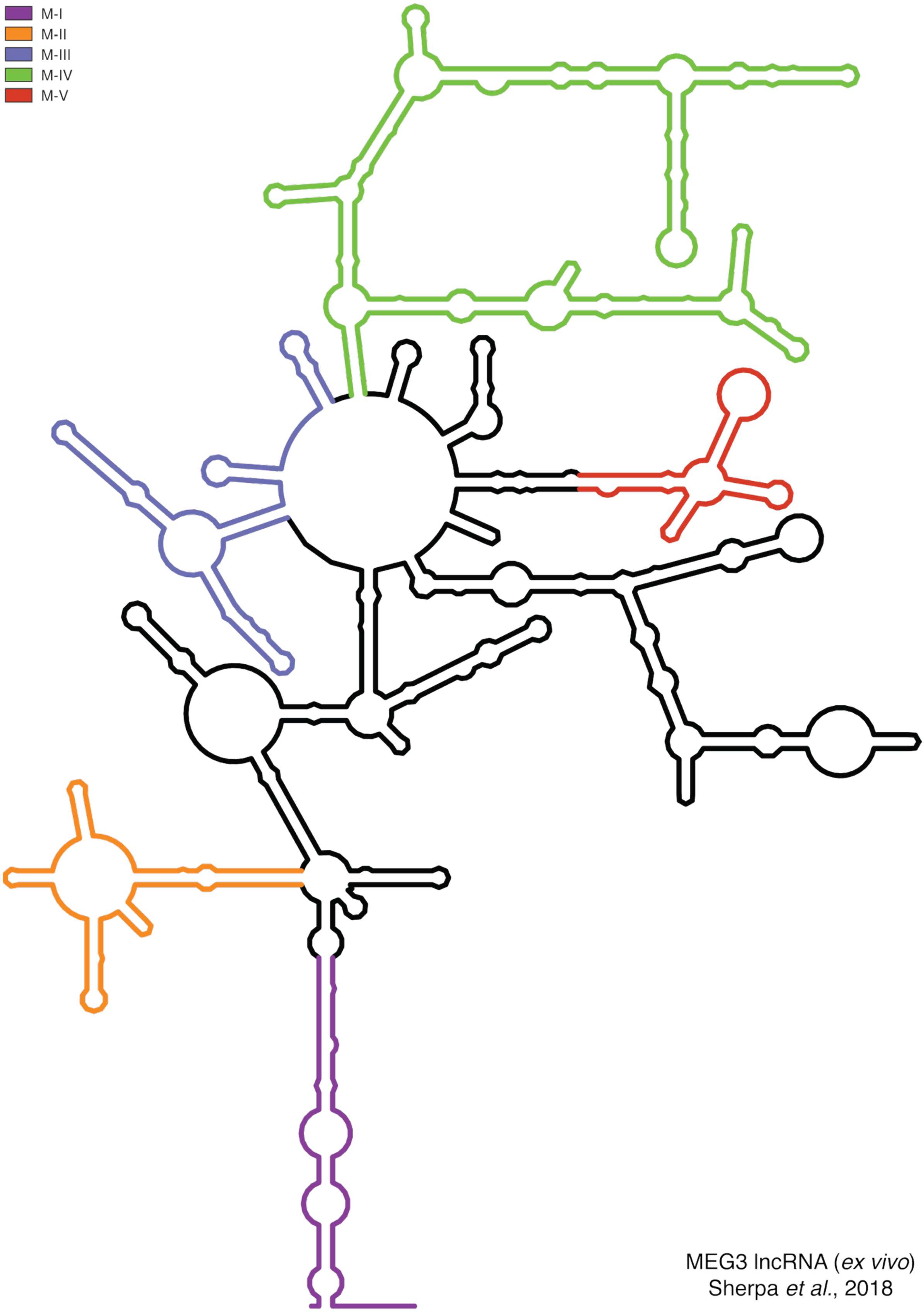


**Supplementary Figure 3.** Example of structural domain annotation in Outline mode for the human MEG3 lncRNA *ex vivo* structure from Sherpa *et al*., 2018.
